# Elevated rate of spontaneous indels in the copepod *Eurytemora affinis* species complex

**DOI:** 10.64898/2026.12.18.775343

**Authors:** Jacob Fredette-Roman, Zhenyong Du, Kirsten Gahan, Katelyn Sesolak, Nathaniel Sharp, Carol Eunmi Lee

**Affiliations:** Department of Genetics, University of Wisconsin–Madison, Madison, WI 53706, USA; Department of Biology, University of Wisconsin–Madison, Madison, WI 53706, USA

**Keywords:** Zooplankton, copepod, mutation accumulation, insertion, deletion

## Abstract

Mutation rates are known to vary by multiple orders of magnitude across different species and several-fold across genotypes within the same species. Despite this broad range, experimental estimates of mutation rates are sparse throughout the tree of life. While Arthropoda is the largest and most diverse phylum in Animalia, direct estimates of mutation rate are mostly limited to the fruit fly *Drosophila* and a small collection of other insects, and estimates of crustacean mutation rates are confined to the water flea *Daphnia*. To improve our understanding of how the mutation profile has evolved among animal phyla, we estimated the germline mutation rate of the abundant and widespread copepod species, *Eurytemora carolleeae* (Atlantic clade of the *E. affinis* species complex), using a mutation accumulation approach followed by whole-genome sequencing. We estimate a single-nucleotide mutation rate of 6.55 × 10^−9^ per base pair per generation, which is similar to estimates for *Drosophila melanogaster* and *Daphnia magna*. Additionally, we found an elevated rate of short indels compared to other arthropod taxa as well as an insertion bias, which is uncommon among the invertebrates studied to date. The pattern of spontaneous mutations we observed resembled the pattern of standing polymorphism in *E. carolleeae*, but was distinct from that of other arthropod species due to an unusually low transition/transverstion ratio and elevated rate of indels. Overall, our study suggests that there is much biological diversity in mutation patterns yet to be discovered, including in ecologically important taxa.

## Introduction

Mutations are the fundamental source of genetic variation in all living organisms, driving evolution by providing the raw material upon which natural selection and genetic drift can act. While the evolutionary importance of mutations is well appreciated, many questions remain regarding the factors affecting their occurrence and persistence within populations. Furthermore, basic mutation rate estimates have mostly been obtained for model organisms and fast-growing microbes, leaving many ecologically important clades ignored (Lynch et al., 2023).

Among the most vital components of estuarine food webs is the copepod *Eurytemora affinis* species complex. In many estuaries throughout the Northern Hemisphere, *E. affinis* complex dominates the zooplankton communities and is among the most abundant source of food for many species of fish, shrimp, and mysids (Dauvin & Desroy, 2005; Livdāne et al., 2016; Simenstad et al., 1990). This species complex is known to occupy environments spanning a wide salinity range (Lee, 1999, 2000; Lee et al., 2003), and has been shown to repeatedly evolve in response to increasing temperature and decreasing salinity both in nature and in laboratory selection experiments (Lee, 2021; Souissi et al., 2016; Souissi et al., 2016; Stern et al., 2022; Stern & Lee, 2020). While previous research has found signatures of parallel selection on standing variation in wild *Eurytemora* populations (Stern et al., 2022; Stern & Lee, 2020), it remains unknown to what extent the mutation profile of *E. affinis* has shaped its evolutionary trajectory. Population genetic models of *E. affinis* evolution have relied on mutation rates from the distantly related *Drosophila melanogaster* (Du et al., 2025; Wirtz et al., 2026), as experimental mutation rate estimates have not been available for any copepod species.

Comparisons of mutation rate estimates across species have revealed interesting relationships between the single-nucleotide mutation rate and various aspects of life history, physiological traits, and effective population size (Kuo & Ochman, 2009; Lynch, 2010). These comparisons have in turn have informed theoretical predictions about mutation rate evolution (Lynch et al., 2016, 2023; Sung et al., 2012). While these predictions have leveraged the growing ease with which mutation rate estimates can be made as whole-genome sequence data become cheaper and more accessible, there are still relatively few reliable mutation rate estimates across the tree of life. This paucity of estimates is particularly true among species of Arthropoda. Despite accounting for over 80 percent of all known living animal species, arthropods make up less than 20 percent of eukaryotic species for which we have mutation rate estimates from mutation accumulation (MA) or parent-offspring trio studies (Wang & Obbard, 2023). Furthermore, most MA studies on arthropods have focused on model systems within *Daphnia* and *Drosophila*, leaving mutation rate estimates sparse within the most diverse phylum of animals.

To help fill this gap in knowledge and further our understanding of mutation rate evolution across Arthropoda, we characterized the rate and spectrum of spontaneous mutations in the *E. affinis* complex, focusing on the Atlantic clade, *Eurytemora carolleeae* (Alekseev & Souissi, 2011; Lee, 2000). We performed an MA experiment using 34 lines of *E. carolleeae* derived from an inbred strain representing a shared genetic background. We maintained the MA lines through isofemale bottlenecks for 3-5 generations per line, for a total of 139 generations. This approach limited the effective population size (*N_e_*) in our lines, such that most new mutations would have the same probability of fixation as a neutral allele, allowing us to measure mutation patterns without bias from selection (Halligan & Keightley, 2009).

We employed a genome amplification procedure to achieve the requisite amount of DNA for whole-genome sequencing from a single adult copepod from each MA line. Our initial results, which included replicated DNA amplification and sequencing for a small subset of lines, indicated a high potential for false positives. Therefore, our final dataset included technical replicates for all 34 sequenced MA lines. Whole genome sequencing of our MA lines revealed a single-nucleotide mutation (SNM) rate close to previous estimates for *Drosophila melanogaster* and *Daphnia magna*. However, we found significant differences in the spectrum of mutations between *E. carolleeae* and other arthropods, including an unusually low transition to transversion ratio and a significantly elevated rate of short insertions and deletions.

## Materials and Methods

### Generation of MA lines

Our MA lines originated from an inbred line produced from a wild population belonging to the Atlantic clade of the *E. affinis* species complex (*E. carolleeae*) that was collected in Baie de L’Isle-Verte, St. Lawrence Estuary, Quebec, Canada in October of 2008 (48°00’14”N, 69°25’31”W). To reduce heterozygosity of the wild sample, the inbred line VA-1 was generated through 30 generations (2.5 years) of full-sibling mating. To initialize our MA lines, we isolated 80 individual gravid females belonging to the VA-1 line. We also sampled 50 additional adult individuals from the VA-1 line (approximately 25 males and 25 females) to serve as the ancestral control, representing genetic diversity in the VA-1 line prior to mutation accumulation.

### Mutation accumulation experiment

For the MA experiment, we established 80 lines, of which 34 lines survived for 3-5 generations (see details below). We maintained the MA lines on a 15L:9D light cycle at 12°C in 50 ml beakers containing 15‰ (approximate parts per thousand salinity) saline water (0.2 μm pore filtered) made with Instant Ocean (Catalog No. SS15-10, Blacksburg, VA) along with 20 mg/l Primaxin to avoid bacterial contamination. We changed water weekly and fed copepods the marine alga *Rhodomonas salina* three times per week. After the original gravid females laid their eggs, we removed them from their beakers and allowed the offspring to grow, reproduce, and produce another generation of gravid females. We then isolated those gravid females into their own 50 ml beakers and repeated this process for a total of five generations for each MA line. Due to the challenges associated with handling copepods, which are invisible to the naked eye at the early naupliar stages, we anticipated some loss of MA lines throughout the experiment. To help mitigate this loss, we maintained backup replicates of each line using a second gravid female, which we used when a main line did not produce viable offspring. From our original 80 lines, 12 survived until generation three, 7 survived until generation four, and 15 survived to generation five. Individual adults from these lines were frozen for DNA extraction and sequencing.

### DNA extraction, amplification, and sequencing

We extracted DNA from 34 individual copepods representing 34 MA lines. We used a CTAB-based phenol-chloroform/isoamyl alcohol method to extract DNA from individuals, as well as the pooled animals representing the ancestor (Du et al., 2025). We quantified DNA yield using the Qubit dsDNA HS Assay Kit (Life Technologies, Grand Island, NY) and found that copepods yielded about 10 ng DNA per individual, which was insufficient for genomic DNA sequencing. To improve our yield, we amplified DNA belonging to individual animals using the REPLI-g Single Cell kit (Qiagen, Hilden, Germany), which we chose due to its low error rate compared to other DNA amplification kits (Biezuner et al., 2021).

Library preparation and sequencing of amplified DNA were completed by Novogene (Sacramento, CA, USA) using an Illumina NovaSeq6000 platform with paired-end 150-bp reads (Illumina, San Diego, CA, USA). The average coverage per MA line before screening was 18.87x, and the average coverage of the sequenced ancestor was 40.05x.

To quantify the error rate of the amplification kit to avoid biasing our estimates of mutation rates, we originally replicated the amplification process for five randomly chosen MA lines and sequenced these separately to serve as technical replicates; we found that only 0.31% of variants were shared between these technical replicate pairs, indicating a high rate of error introduced by the DNA amplification kit. The “true” variants detected in both technical replicates did not show a strong deviation from the “false” variants with respect to any hard filtering metrics, so we were unable to apply hard filtering criteria to the remaining 29 lines. After discovering that most variants were not called in both copies of these technical replicates, we repeated the amplification and sequencing process for the remaining 29 lines, such that our final dataset included technical replicates for all 34 MA lines.

### Analysis of MA line sequences

We called variants in sequences of our MA lines to identify new mutations that arose during the experiment. We used BBduk v39.01 (Bushnell, 2014) to remove adapter sequences and Trimmomatic v0.39 (Bolger et al., 2014) to trim low quality ends, and then used FastQ Screen v0.15.3 (Wingett & Andrews, 2018) to confirm that contamination was not present in our samples. We aligned trimmed reads to the latest reference genome (Du et al., 2024) using bwa-mem2 v2.2.1 (Li, 2013), removed duplicate reads using Picard MarkDuplicates v3.0.0 (Broad Institute, 2020), and generated gVCF (genomic Variant Call Format) files using HaplotypeCaller, CombineGVCFs, and GenotypeGVCFs in GATK v4.4.0.0 (Poplin et al., 2017).

Because we obtained technical replicate datasets for all 34 MA lines, we only kept variants that were (i) absent in the sequenced ancestor, (ii) only called in both members of a technical replicate pair representing a single MA line, and (iii) present at sites for which GATK called genotypes for at least 80% of all MA sample pairs. These criteria enabled us to have a high confidence variant callset without using additional filters, because it is exceedingly unlikely that the same error would arise twice across two independent iterations of DNA amplification, library prep, sequencing, and variant calling. We also removed variants present in repetitive regions of the genome, as it is difficult to reliably identify variants in repetitive elements using short read sequence data. Our final callset including identifier tags used for analyses is in Table S1.

We categorized single-nucleotide variants within 1,000 bp of each other in the same sample as a multi-nucleotide mutation event (MNM), with each cluster counted only once for mutation rate estimations. We classified cases where at least one variant in a cluster was an insertion or deletion as a “complex” mutation event. Unless otherwise noted, our SNM rate estimates exclude MNMs, and our indel rate estimates include complex events. For the single-base substitution comparisons across species and transition/transversion ratio calculations, we considered all SNVs that were part of both MNMs and complex mutations.

### Estimation of mutation rates

We estimated mutation rate with precision by developing a correction that accounts for heterozygosity decay under full-sib mating. When MA experiments are conducted by full-sib mating, as opposed to clonal propagation (as in microbes) or tracking single non-recombining chromosomes (as in some *Drosophila* MA experiments), simply dividing the number of mutations by the number of generations (multiplied by the number of sites and lines) does not result in an accurate mutation rate estimate, especially when MA took place over relatively few generations. If both homozygous and heterozygous variants are included, the mutation rate will be overestimated because more than one copy of each chromosome is effectively being included in the numerator but not the denominator. If only homozygous variants are included, the mutation rate will be underestimated because not all true mutations will become homozygous by the time of sequencing. Multiplying the total generation number by two to represent two copies of each chromosome that could have accumulated mutations (as in MA experiments with asexual diploids) would be an “overcorrection”, resulting in a severe underestimate of the true mutation rate.

To estimate mutation rate with precision, we developed a correction for the rate denominator based on the rate of heterozygosity (*H*) decay under full-sib mating. Given heterozygosity in the first two generations of *H*_0_ = 1 and *H*_1_ = 1, expected heterozygosity in subsequent generations is given by *H_t_* = 0.5 *H_t_*_–1_ + 0.25 *H_t_*_–2_ (Crow & Kimura, 1970). Using this recursion equation, the “effective” number of generations of MA is approximately:

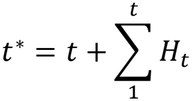

Where *t* is the number of generations of MA and *t*\* is the corrected, “effective”, number of MA generations. For example, with *t* = 5 generations of MA, we have *t*\* = 8.28125. (In the limit, when MA is conducted over many generations, *t*\* = *t* + 5). While most other MA experiments with full-sib mating take place over sufficient generations that this correction would not impact mutation rate estimates significantly, this same correction method was recently used in a study by Melde et al. (2026), which conducted MA over ∼20 generations in *D. melanogaster*.

To test this correction, we performed simulations of mutation accumulation using the number of lines and generations of our experiment (12 lines with 3 generations, 7 lines with 4 generations, and 15 lines with 5 generations; see Table S2). We used a true mutation rate of 6 × 10^−9^ and 2.69 × 10^8^ sites per haploid genome, allowing for chromosome segregation and one recombination event per chromosome arm per generation, with one random individual “sequenced” from each line at the end of MA. We performed 5000 simulations and estimated mutation rates using either *t* or *t*\*. As expected, without the correction, mutation rates were overestimated by 70% on average, with no overlap with the true rate (Fig. S1). Using the corrected generation number, mutation rate estimates were essentially identical to the true rate on average (0.00078% lower). We therefore proceeded to use *t*\* for our mutation rate estimates.

### Comparisons of mutation profiles across species

We compared our mutation profile observations with data from *Daphnia magna* (Ho et al., 2020; Ho & Schaack, 2021), *Daphnia pulex* (Flynn et al., 2017; Keith et al., 2016), *Daphnia galeata* (Pfenninger et al., 2022), and *Drosophila melanogaster* (Melde et al., 2026; Schrider et al., 2013; Sharp & Agrawal, 2016). Some elements of different mutation profiles were excluded from our analyses due to small datasets or unreported information; the source of each dataset is specified in Table S3. For statistical comparisons of mutation rates and spectra, we used combined estimates across studies, but data on different genetic backgrounds within each species were kept separate in visualizations to show the variation that exists across genotypes within taxa.

## Results

### Use of backup MA lines & increase in generation time during the experiment

We found that MA lines frequently went extinct during the experiment, with only 34 of the original 80 lines surviving for at least three generations of inbreeding. Of those 34 lines, we switched to backups for 16 of them at some point during MA, with one line requiring the use of backups five times over the course of five generations. While the common use of backups could indicate strong inbreeding depression caused by a high frequency of recessive lethal alleles in the starting population, the loss of lines could have also occurred due to random variation in food quality or mechanical issues with the filters used during weekly water changes.

Among the 34 lines which we sequenced, we observed that generation time increased over the course of MA from 27.88 ± 0.38 SE (N = 34) days between the first and second generation to 33.91 ± 0.92 SE (N = 22) days between the third and fourth generation (Fig. 1). Because generation time was measured as the number of days between gravid females appearing in beakers, we did not obtain these data for the fifth generation, as individuals were frozen immediately upon reaching adulthood. A mixed model including generation number as a fixed effect provided a significantly better fit to the data than a null model containing only the random effect of MA line (likelihood ratio test, χ^2^ = 22.06, *P* < 10^−6^), indicating that MA generation number had a significant effect on generation time. This mixed model indicated that generation time increased by 3.25 ± 0.61 SE days for each successive generation of MA.

**Figure 1.**
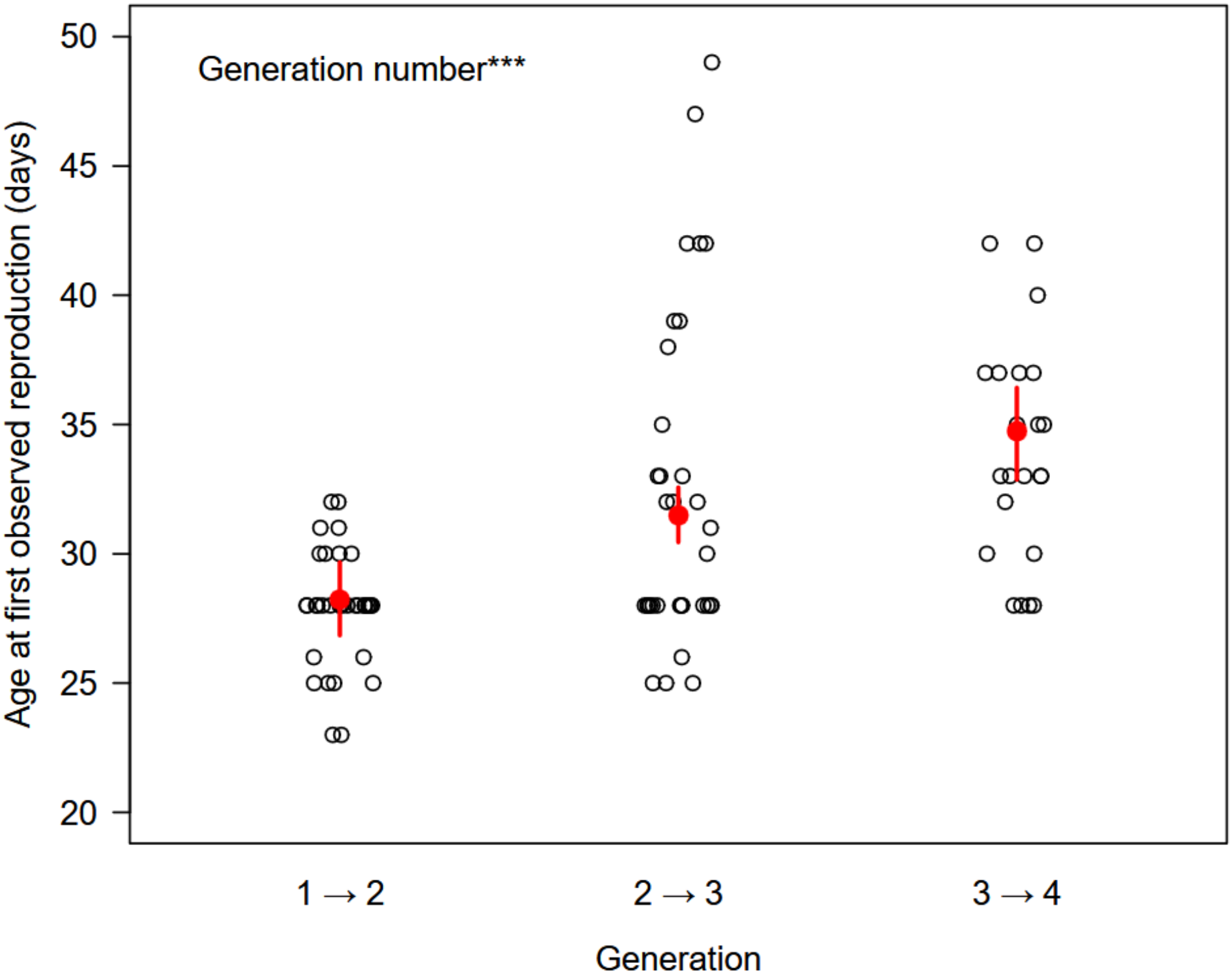
Generation time of lines over the course of the mutation accumulation experiment. We observed an increase in generation time over the course of the experiment. A mixed model including generation number as a fixed effect fit the data significantly better than a null model containing only the random effect of line. Fitted means from the linear mixed-effects regression model as well as 95% confidence intervals are shown in red. Confidence intervals were derived from parametric bootstrapping of the mixed model (1000 simulations), averaged across lines.

### Variant screening following DNA amplification and sequencing

Screening for variants only present in both samples in a technical replicate pair reduced our callset size from 1,539,933 variants to 811, indicating the importance of repeating the DNA amplification and sequencing process for all 34 MA lines. Despite the fact that we initialized MA lines from a lab strain that had been inbred for 30 generations, we also found that several thousand variants were removed by screening for ancestral polymorphisms.

In our sequence dataset, we identified three possible “mutator” MA lines with elevated mutation rates, each of which harbored between 92 and 349 variants that we originally classified as new mutations. Further investigation of these MA lines revealed that the elevated mutation counts were driven by large spatial clusters of variants spanning 188 kilobases to 1 megabase in length, all of which were on Chromosome 4 (Fig. S2, Table S4). We found no evidence that these clusters resulted from structural variation that would appear to a short variant caller as a series of independent SNPs and indels. However, we applied an additional screen for polymorphisms in a separate sequence dataset comprised of several thousand egg sacs and adults belonging to the same ancestral population as our MA lines and found that one of the clusters was eliminated entirely. While the other variant clusters remained, this screen points to ancestral polymorphism that was present prior to the start of MA which we did not capture in our original sequencing effort. Given that these clusters of mutations are unlikely to have arisen during MA, we removed them from our analyses of the mutation profile of *E. carolleeae* but retained the mutations we identified outside of these clusters in the three MA lines.

### Variant effects of new mutations

From our final callset, we examined the impact on protein coding sequence of each mutation using a general feature format (GFF) file generated by Du et al. (2025). To determine whether selection could have biased the accumulation of new mutations over the course of MA, we compared the number of synonymous and nonsynonymous mutations within genic regions, with a null hypothesis that 75% should be nonsynonymous. Our observations were consistent with this expectation (69.4% nonsynonymous; binomial test, *P* = 0.41), indicating that our mutation rate and spectrum measures were not biased by selection.

### Single-nucleotide mutations

We called a total of 811 mutations and categorized them as single-nucleotide mutations (SNMs), indels, multi-nucleotide mutations (MNMs), or complex mutations depending on their distance from other variants (Table 1). We estimated the SNM rate in the MA lines of *E. carolleeae* to be 6.55 × 10^−9^ (95% CI: 5.95–7.21 × 10^−9^). This estimate was significantly higher than those in *Daphnia galeata* (SNM rate = 1.53 × 10^−9^, exact binomial test, Bonferroni-adjusted *P* = 2.16 × 10^−9^), *Daphnia pulex* (SNM rate = 2.76 × 10^−9^, Bonferroni-adjusted *P* < 10^−15^), but statistically indistinguishable from the estimates for *Daphnia magna* (SNM rate = 7.55 × 10^−9^, χ^2^ = 4.75, Bonferroni-adjusted *P* = 0.11) and *Drosophila melanogaster* (SNM rate = 5.69 × 10^−9^, Bonferroni-adjusted *P* = 0.054) after applying a correction for multiple testing (Fig. 2B). The rate estimates used for interspecies comparisons are listed in Table S3.

**Figure 2.**
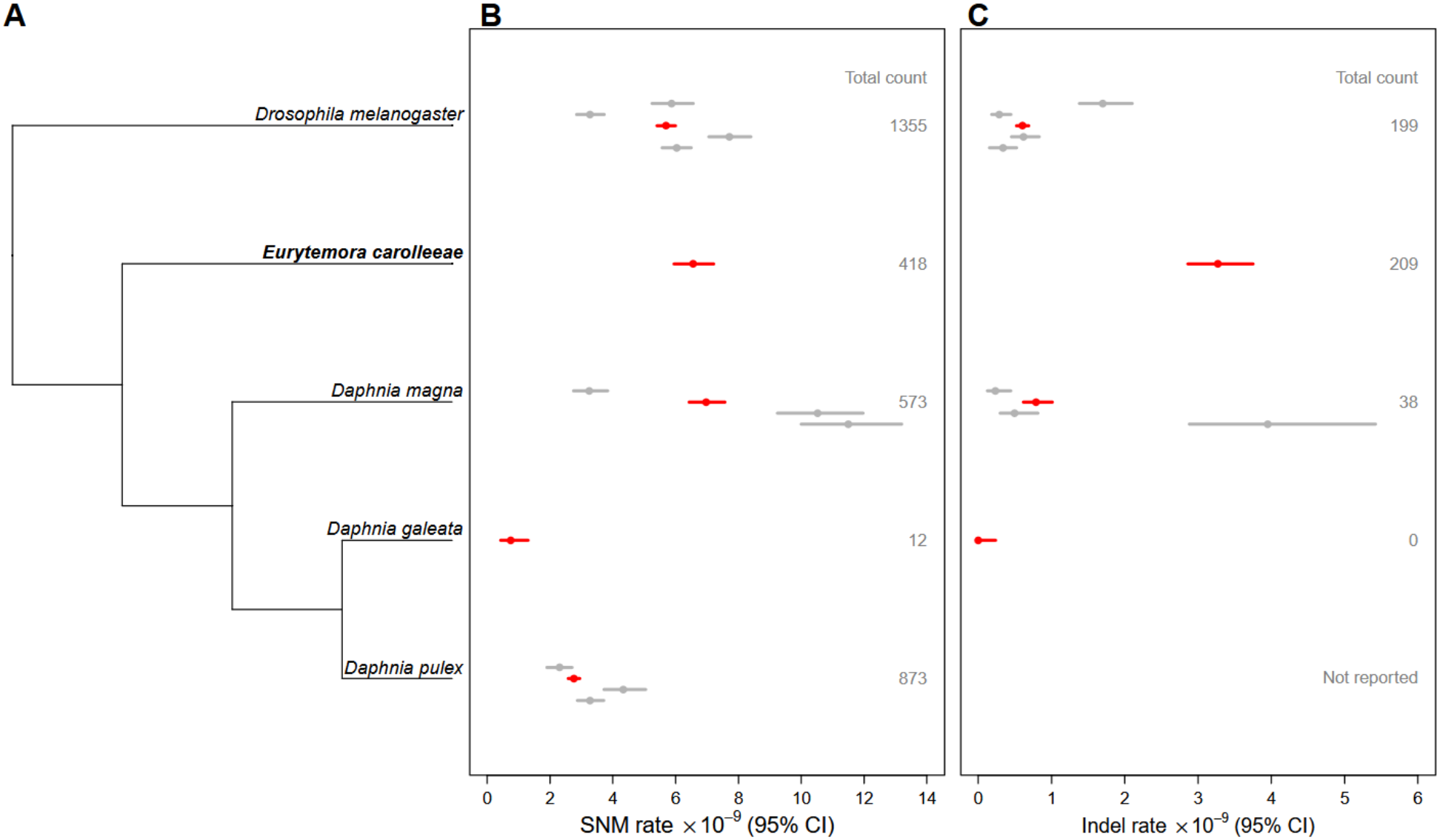
Single nucleotide mutation and indel rate estimates across several arthropod taxa. (A) Based on a recent phylogenetic analysis by Bernot et al. (2023), Branchiopoda and Copepoda are more closely related to each other than to hexapods, including *Drosophila,* within the Pancrustacea clade. The three *Daphnia* species shown here are the only other crustaceans for which direct mutation rate estimates exist. (B) We found that our single-nucleotide mutation rate estimate in *E. carolleeae* was significantly higher than overall estimates in *D. galeata*, *D. pulex*, but was similar to estimates in *D. magna* and *D. melanogaster*. (C) Our estimate of the short indel rate was significantly higher than all three arthropod species with which we made comparisons. Species with multiple estimates across different genotypes are included separately in gray and combined in red (see Table S3). 95% confidence intervals were calculated using the Wilson interval method. The two *D. pulex* MA studies we cite did not report indel rates, so those are absent here.

**Table 1.** Sample sizes, generations, and mutations called.

| N lines | 34 |
|---|---|
| Total generations | 139 |
| Mean coverage | 18.87x |
| Total callable sites | 37,457,245,465 |
| Single-nucleotide mutation | *n* = 418, *μ* = 6.55 (5.95–7.21) × 10<sup>–9</sup> |
| Insertion/deletion | *n* = 209, *μ* = 3.27 (2.86–3.75) × 10<sup>–9</sup> |
| Multi-site mutation | *n* = 37, *μ* = 5.80 (4.21–7.99) × 10<sup>–10</sup> |
| Complex mutation | *n* = 23, *μ* = 3.60 (2.40–5.41) × 10<sup>–10</sup> |

\*Total callable sites are listed prior to the adjustment used for rate calculations (see *Rate calculations* section of Methods).

### Insertions and deletions

We estimated the indel rate in *E. carolleeae* to be 3.27 × 10^−9^ (95% CI: 2.86–3.75 × 10^−9^), which was significantly higher than estimates in the *Daphnia* and *Drosophila* species with which we made comparisons (Fig. 2C; exact binomial tests, all *P* < 10^−15^). Among the indels that arose during MA, we observed 119 insertions and 94 deletions, for an insertion/deletion ratio of 1.22, although the difference between insertion and deletion counts was not significant (binomial test, *P* = 0.10). The mean size of insertions in our dataset was 8.74 bp, while the mean size of deletions was 20.3 bp (Fig. S3). We also obtained rate estimates for multi-site and complex mutations (Table 1), but these are sparsely reported in other taxa and were therefore excluded from across-species comparisons.

### Substitution spectrum

We compared the types of substitutions that occurred in our MA experiment to those in other arthropod species (Table S3). We tested the distribution of substitution types at C:G sites versus A:T sites separately due to across-species differences in A:T richness (Thomas et al., 2020). While we statistically compared SNM spectra across species using the counts of each SNM type, we also visually compared the conditional rate of each individual SNM type across species (Fig. S4). We detected significant differences between the spectra of SNMs at C:G sites for *E. carolleeae*, *D. melanogaster*, *D. magna*, and *D. pulex* (Fig. 3A; 4 x 3 chi-square test: χ^2^ = 110.21, *P* < 2.2 ×10^−16^). To determine which SNM types were driving this difference, we performed a series of 2 x 3 chi-square tests comparing *E. carolleeae* and each other species. These tests indicated that *E. carolleeae* differed in the types of SNMs arising at C:G sites compared to *D. magna* (χ^2^ = 13.18, Bonferroni-adjusted *P* = 0.0041) and *D. pulex* (χ^2^ = 16.44, Bonferroni-adjusted *P* = 8.1 × 10^−4^), but not *D. melanogaster* (χ^2^ = 4.004, Bonferroni-adjusted *P* = 0.41). We examined standardized residuals in our contingency tables to determine which SNP types contributed most to differences between both species pairs and found that relative to *D. magna*, *E. carolleeae* had a higher proportion of C:G to A:T substitutions and C:G to G:C substitutions, but a lower proportion of C:G to T:A substitutions. Compared to *D. pulex*, *E. carolleeae* had a higher proportion of C:G to G:C and C:G to T:A substitutions but a lower proportion of C:G to A:T substitutions. While we also found a significant difference in the spectrum of SNMs at A:T sites across species (4 x 3 chi-square test: χ^2^ = 15.59, *P* = 0.016), none of the pairwise follow-up tests showed significance following a Bonferroni correction.

**Figure 3.**
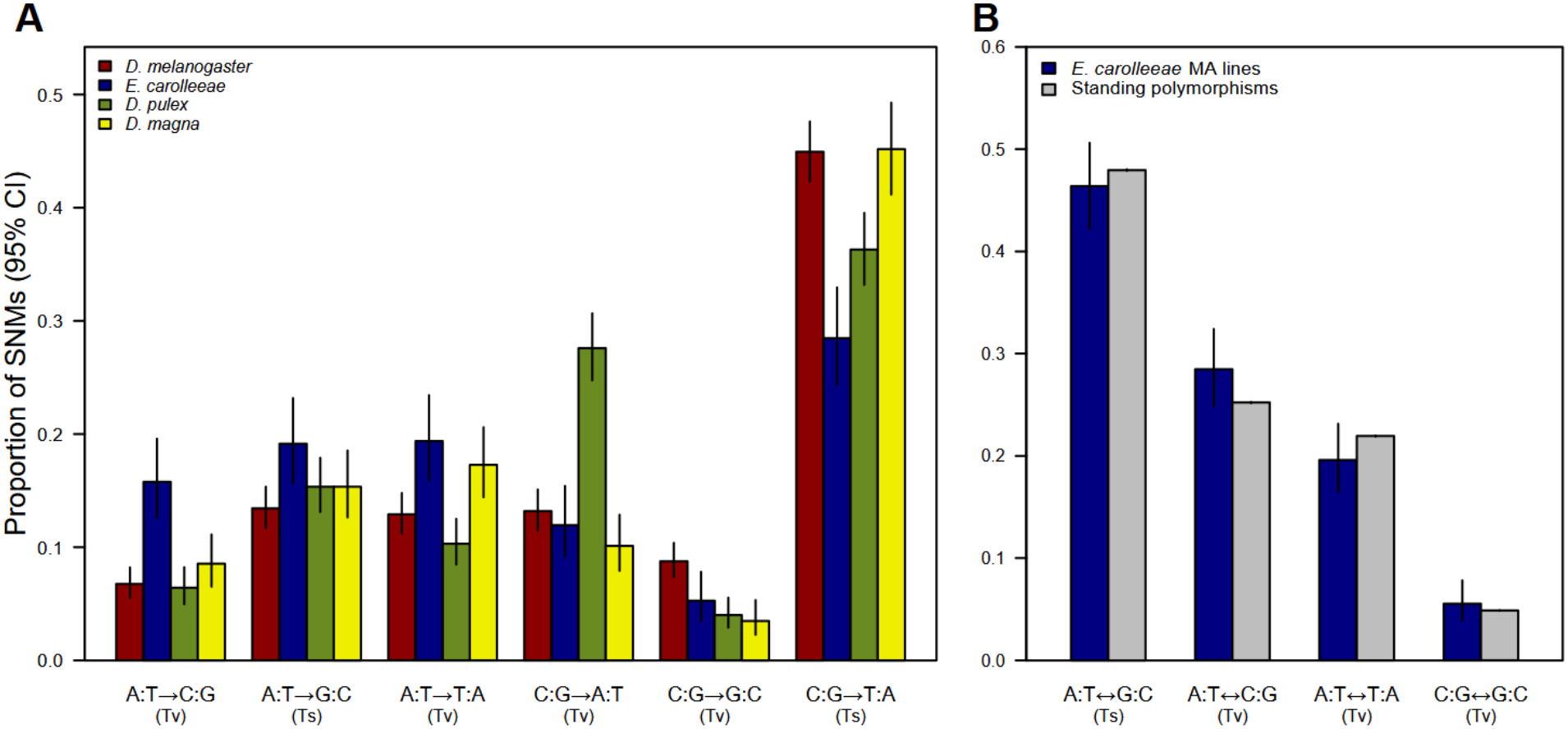
Substitution spectra across taxa and comparison with standing polymorphisms. (A) We compared the spectrum of single nucleotide mutations (SNMs) in our experiment to three other arthropod species with large MA datasets and found that the proportion of mutations across six categories differed significantly between the four species. Specifically, *D. pulex* showed a strongly elevated share of C to A transversions relative to *E. carolleeae*, and *D. magna* showed a strongly elevated share of C to T transitions relative to *E. carolleeae*. We excluded data from *Daphnia galeata* because the dataset of 12 total SNMs was insufficient for comparison. (B) The distribution of SNM proportions did not differ significantly between the mutations called in our experiment and standing polymorphisms from a wild *E. carolleeae* population. 95% binomial confidence intervals were calculated using the Clopper-Pearson method. Confidence intervals for polymorphism dataset in (B) may be difficult to see due to large sample size (N > 2,000,000 variants).

We found that transversions outnumbered transitions in our experiment, with a Ts:Tv ratio of 0.909 (95% CI: 0.749 – 1.100). While we found lower Ts:Tv ratios in a specific *D. melanogaster* genotype (Schrider et al., 2013) and a specific *D. pulex* genotype (Flynn et al., 2017), combining SNM spectra across studies for each species revealed that our *E. carolleeae* strain had a lower Ts:Tv ratio than the overall estimate in *D. melanogaster* (2 x 2 chi-square test: χ^2^ = 19.4, *P* = 1.1 × 10^−5^) and *D. magna* (χ^2^ = 15.9, *P* = 6.8 × 10^−5^), but not *D. pulex* (χ^2^ = 1.70, *P* = 0.19) (Table S3).

We also compared the distribution of SNMs in our experiment to a dataset of about 2 million standing polymorphisms in a wild *E. carolleeae* population originally used by Du et al. (2024) (Fig. 3B). Because we could not distinguish between derived and ancestral alleles in the polymorphism dataset, we could not assign a direction to each substitution. This creates an ambiguity where a site polymorphic for C:G and T:A could represent a T to C substitution or a C to T substitution, and we therefore merged those types of mutations for this comparison. Likewise, we combined C:G to A:T and A:T to C:G groups. The two substitution types representing transversions between complementary base pairs are unaffected, such that we had four categories of substitution types for comparisons with the polymorphism dataset. We found no significant difference in the distribution of SNM categories between the wild population and the mutations in our experiment (2 x 4 chi-square test: χ^2^ = 4.4, *P* = 0.22).

We also compared the rate of SNMs in our experiment across different trinucleotide contexts (Fig. 4), accounting for differences in callability throughout the genome. Firstly, we used chi-square goodness of fit tests to determine that mutations accumulated randomly across trinucleotide contexts with a central adenine (Fig. 4A, 16 categories, χ^2^ = 26.55, Bonferonni-adjusted *P* = 0.075) and contexts with a central cytosine (Fig. 4B, 16 categories, χ^2^ = 21.8, Bonferonni-adjusted *P* = 0.24). Despite the non-significant result among C sites, we compared the mutation rates at CpG sites and non-CpG sites with a central cytosine given the strong evidence for elevated mutability at CpG sites in other arthropod MA studies (Ho et al., 2020; Sharp & Agrawal, 2016). Among contexts with a central C:G, we found that mutations were about twice as likely as expected to occur at CpG sites compared to non-CpG sites (Fig. 4C, binomial test: *P* = 5.8 × 10^−4^; expected frequency = 0.085, observed frequency = 0.162).

**Figure 4.**
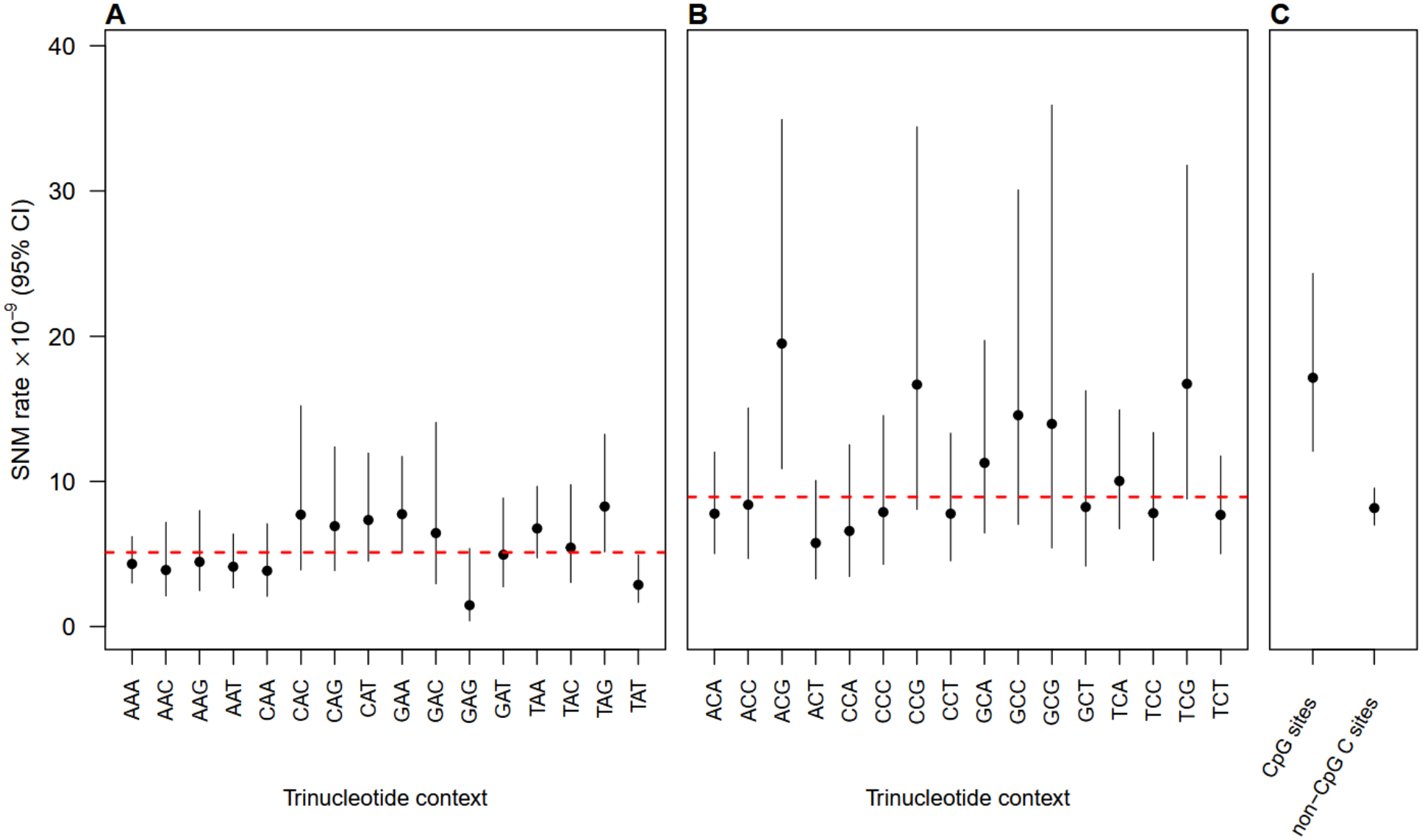
Conditional single nucleotide mutation rate estimates in *E. carolleeae* in different trinucleotide contexts. We found that SNMs were distributed randomly across three base pair contexts with a central adenine (A) and a central cytosine (B) when accounting for differences in trinucleotide callability across the genome. (C) Within C:G sites, we found a significantly elevated SNM rate at CpG sites compared to non-CpG sites. Red lines indicate the conditional rate averaged across the trinucleotides with a central adenine and cytosine, respectively. 95% confidence intervals were calculated using the Wilson method.

## Discussion

Mutation rates are known to vary significantly across the tree of life, across major phyla, and even within populations of the same species. Despite this variation, classifications of mutation profiles remain rare relative to species diversity, particularly in species of Arthropoda. Here, we report direct estimates of mutation rates and spectra for *Eurytemora carolleeae*, which is the Atlantic clade of the *E. affinis* species complex (Du et al., 2024, 2025; Lee, 1999, 2000). Populations of the *E. affinis* complex are vital to estuarine food webs across the Northern Hemisphere, sustaining major fisheries (Dauvin & Desroy, 2005; Simenstad et al., 1990). Populations of *E. carolleeae* have demonstrated the ability to invade independently from multiple saline estuaries along the Atlantic coast of North America into freshwater lakes (Lee, 1999; Winkler et al., 2008), crossing a major evolutionary and physiological barrier in the process (Lee, 2016; Lee et al., 2003). As such, characterizing the fundamental parameters driving genetic variation in this species will improve our understanding of the invasive mechanism of *Eurytemora*, as mutation rate has long been considered a fundamental parameter governing the “evolvability” of a population in changing environments (Keightley, 1998; Lee & Gelembiuk, 2008; Wagner & Altenberg, 1996). Our characterization of the mutation profile in *E. carolleeae* also provides insights into how the mutational process has evolved across different arthropod species. To our knowledge, this is the first mutation accumulation experiment in any non-*Daphnia* crustacean.

We observed a significant decline in fitness over the course of our MA experiment, as measured by generation time (Fig. 1). This was not a surprising result, as MA studies in other species have often detected fitness declines as deleterious mutations arise in the genome (Halligan & Keightley, 2009). While it is possible that the fitness effects of new mutations were driving the increase in generation time, it is also possible that the ancestral population was harboring recessive deleterious alleles that affected fitness only after the loss of heterozygosity caused by further inbreeding. Highly deleterious recessive alleles have been found to be common in *D. melanogaster* (Gao et al., 2011; Marion et al., 2026; Tiong et al., 1985), and although our ancestral strain was inbred to reduce heterozygosity prior to MA, we still detected several thousand segregating variants in our ancestral sample, representing standing genetic variation in the starting population.

Following the analysis of our original dataset, very few variants were shared between the five pairs of samples for which we initially repeated DNA amplification and sequencing, indicating a high error rate introduced by the DNA amplification procedure. While we originally planned to apply a correction factor to the non-replicated samples based on the false positive rate inferred from the technical replicates, we decided to re-amplify and sequence DNA from the remaining 29 lines after discovering that only about one in 300 variants could be classified as a real mutation. Fortunately, the replicated amplification and re-sequencing of all 34 lines gave us a high confidence callset without the need for additional filtering. Although the apparently high error rate of the amplification kit raised concerns about the fidelity of polymerases used for DNA amplification in the context of high-sensitivity studies such as this one, all other MA studies that we could find either (i) achieved sufficient DNA yield from a single individual, or (ii) pooled individuals in the last generation of MA prior to DNA extraction.

The spontaneous single-nucleotide mutation rate of *E. carolleeae* reported here was significantly higher than the overall estimates for *Daphnia pulex* and *Daphnia galeata*, and not significantly different from aggregates of estimates for *Daphnia magna* or *Drosophila melanogaster* (Fig. 2B). Based on the phylogenetic relationships between these species (Bowman, Jr. & Post, 2023) (Fig. 2A), it is possible that *D. pulex* and *D. galeata* evolved higher fidelity DNA replication and repair mechanisms following the split from *D. magna*, perhaps driven by their greater effective population sizes (Pfenninger et al., 2022).

We also estimated the rate of short indels in *E. carolleeae* to be significantly higher than the three species with which made statistical comparisons (Fig 2C). According to a collection of estimates reported by Lynch et al. (2023), the only species with recorded indel rates higher than *E. carolleeae* are *Caenorhabditis elegans* (Denver et al., 2004) and the bacteria *Mycoplasma mycoides* (Moger-Reischer et al., 2023). This result was unexpected, as arthropods on average have been found to have among the lowest indel mutation rates among multi-cellular species (Wang & Obbard, 2023). While indels are more likely to be introduced in repetitive elements of the genome (Garcia-Diaz & Kunkel, 2006), the removal of repetitive elements from our mutation callset indicates that this high indel rate persists across functional DNA. It is possible that the *E. carolleeae* genome exhibits an elevated occurrence of double-strand breaks, which are known to cause short indel mutations, while retaining rates of base misincorporation comparable to closely related species (Kunkel, 2009; Sung et al., 2016). In addition to inducing short insertions and deletions, DNA double-strand breaks have also been shown to cause chromosomal translocations (Povirk, 2006). Given that recent synteny analyses have revealed frequent chromosomal fusions and fissions leading to substantial variation in chromosome numbers across the crustacean class Copepoda and especially within the *Eurytemora affinis* species complex (Du et al., 2024, 2025), the high indel rate we find in this study is another potential clue that copepod genomes exhibit an elevated incidence of double-strand breaks. However, more research is needed to determine whether these two patterns observed in the genome architecture of *E. carolleeae* are driven by the same molecular mechanism.

We also examined the trinucleotide context of single-base substitutions from our experiment (Fig. 4), as mutation rate throughout the genome has previously been shown to differ substantially according to the surrounding DNA sequence (Oman et al., 2022). As expected, we saw significant variation across 3-base-pair groups, which has been found in several other arthropod studies (Ho et al., 2020; Schug et al., 1998; Sharp & Agrawal, 2016). In particular, we observed significantly higher SNM rates at CpG sites, in which a cytosine was followed directly by a guanine, compared to non-CPG sites with a central cytosine. This finding supports a multitude of other studies documenting that CpG sites have the highest SNM rate across several species (e.g. Behringer & Hall, 2016; Hodgkinson & Eyre-Walker, 2011; Ikehata et al., 2000), potentially due to deamination of methylated cytosines (Razin & Riggs, 1980). The elevated SNM rate at CpG sites in *E. carolleeae* supports a previous analysis by Du et al. (2024), which found genome-wide signatures of CpG depletion in gene bodies, indicating that CpG sites are highly mutable in *E. carolleeae*. While our study was not designed to address whether the mutability of CpG sites was caused by DNA methylation, it nevertheless adds to a body of research suggesting that many SNMs are driven by the mutability of CpG sites across diverse taxa.

Our across-species comparisons of mutation profiles highlight the already well-established diversity of mutation rates and spectra that exists within major phyla across the tree of life. For example, within *Daphnia* alone, the estimates we gathered from other studies showed a nearly 10-fold difference between the overall SNM rate of *D. magna* and *D. galeata* (Fig. 2B). In addition to the interspecies comparisons of mutation rates, we also recapitulate the wide range of mutation rate variation comparing different populations within the same species (Table S3), particularly in *D. melanogaster* and *D. magna* (Ho et al., 2020; Schrider et al., 2013). This diversity of mutation profiles at the intra-species level calls attention to an important caveat of our study; by completing this experiment in only one genetic background, we potentially failed to capture the extent to which mutation rates and spectra vary across different clades (sibling species) belonging to the *E. affinis* species complex. While we selected the genetic background of our study due to its extensive use as a model for zooplankton invasion dynamics and rapid adaptive evolution (Lee, 2016, 2021, 2025; Lee et al., 2003; Stern & Lee, 2020), future work could elucidate the variation in mutation rate across Copepoda using a similar experimental design with the sibling species *E. gulfia* or *E. affinis* proper, or even other commonly studied copepod species such as the tidepool copepod *Tigriopus californicus*. Nevertheless, as the first MA study done in any copepod species, our characterization of mutation dynamics in *E. carolleeae* provides a more suitable set of statistics for use in future evolutionary models, while contributing to our understanding of mutation rate evolution across the tree of life.

## Data availability

Sequence data are available from the National Center for Biotechnology Information Sequence Read Archive (accession no. PRJNA1400002). R scripts used to filter sequence data, analyze results, and generate figures are available on figshare (DOI 10.6084/m9.figshare.32552310). Additional data are available as supplementary information.

## Acknowledgements

This work was funded by National Science Foundation grants IOS-2412790, DEB-2055356, OCE-1658517, and French National Research Agency ANR-19-MPGA-0004 to CEL and by the National Institute of General Medical Sciences of the National Institutes of Health under award number R35GM154954 to NPS. We thank Alexander Taylor, Joye Yifei Zhou, Samuel Lu, and Conor Bendett for maintaining algae cultures and preparing water for MA line maintenance, and Angelis Pulz for helping to establish the inbreeding protocol.

