## Supplementary figures for "Elevated rate of spontaneous indels in the copepod *Eurytemora affinis* species complex"

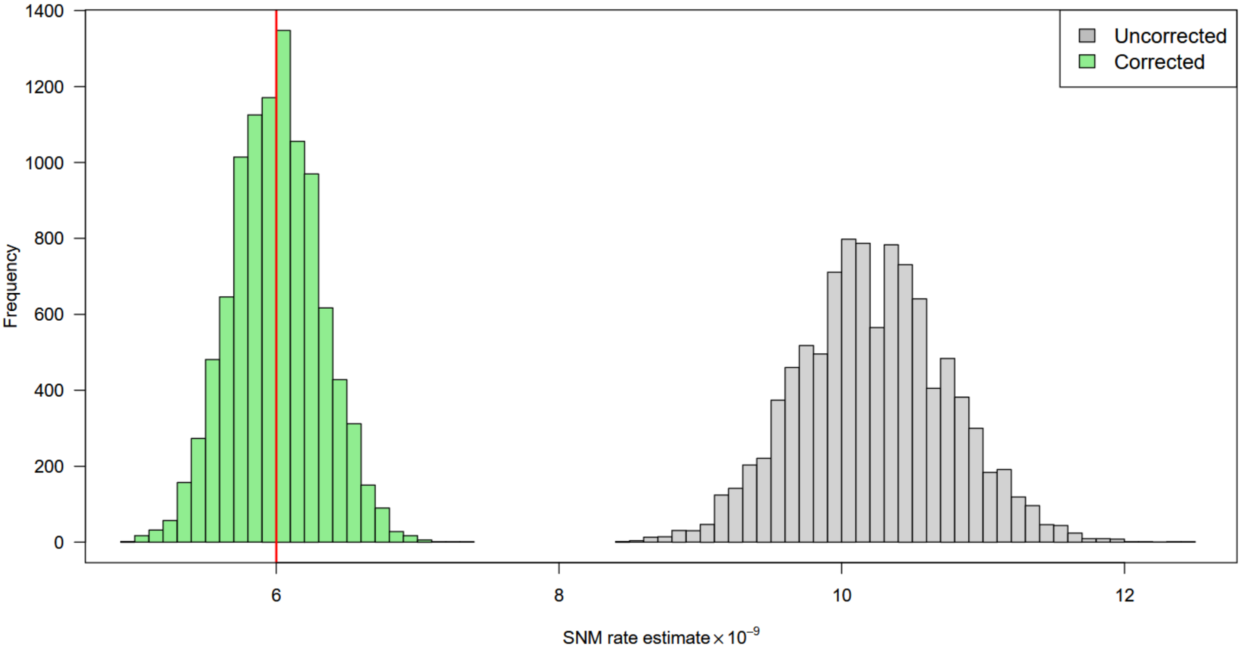


**Supplemental figure 1.** We simulated 5,000 mutation accumulation experiments using a Wright-Fisher model with the same inbreeding structure and distribution of generation numbers as our experiment, assuming a true single-nucleotide mutation rate of $6 \times 10^{-9}$ (red line). For each simulation, we then estimated the SNM rate with and without the correction we used. Our correction yielded an average rate estimate that was 0.00078% lower than the true value, while leaving the generation number uncorrected yielded a 70% overestimate of the SNM rate on average.

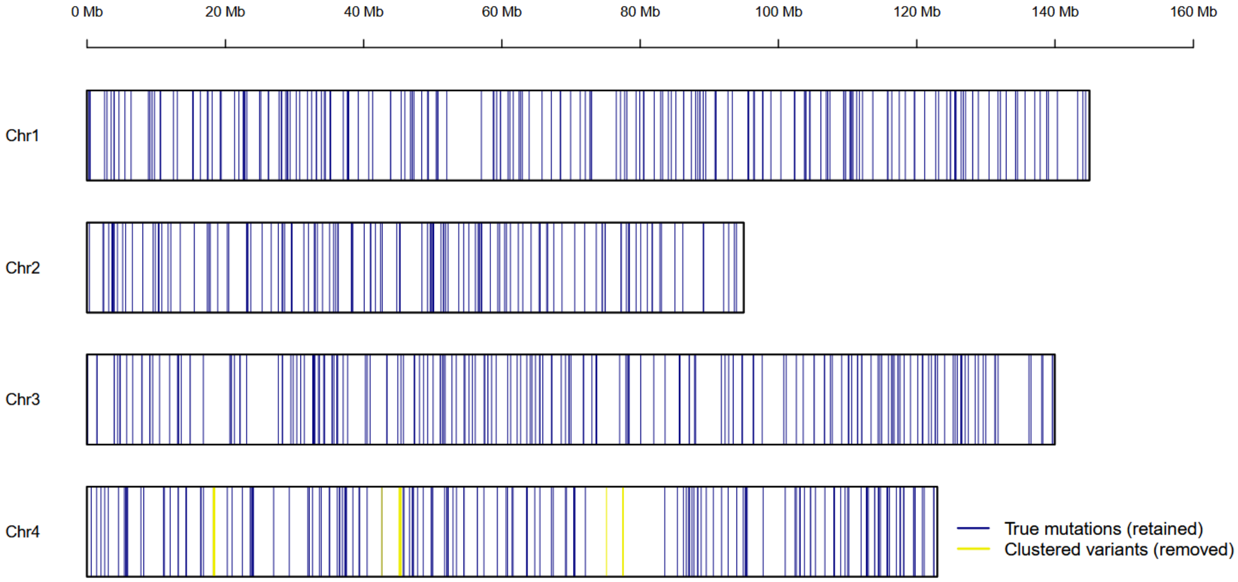


**Supplemental figure 2.** We visualized the location of variants we classified as mutations (blue) and variant clusters (yellow) that we discarded due to evidence that they were likely present prior to the start of mutation accumulation (see *Variant screening following DNA amplification and sequencing* section of results).

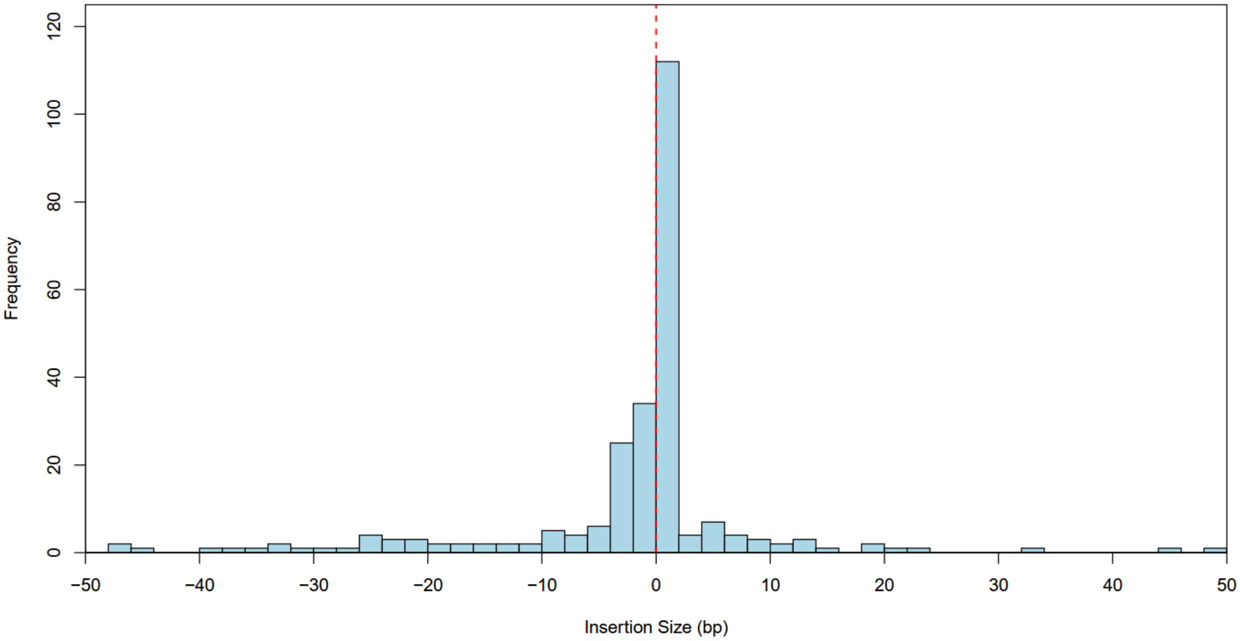


**Supplemental figure 3.** We identified 151 insertions and 119 deletions in our MA lines, indicating a bias for short insertions in *E. carolleeae*. We did find, however, that deletions tended to be larger than insertions; deletions had a mean size of 20.3 bp (median = 4 bp), while insertions had a mean size of 8.74 bp (median = 1 bp).

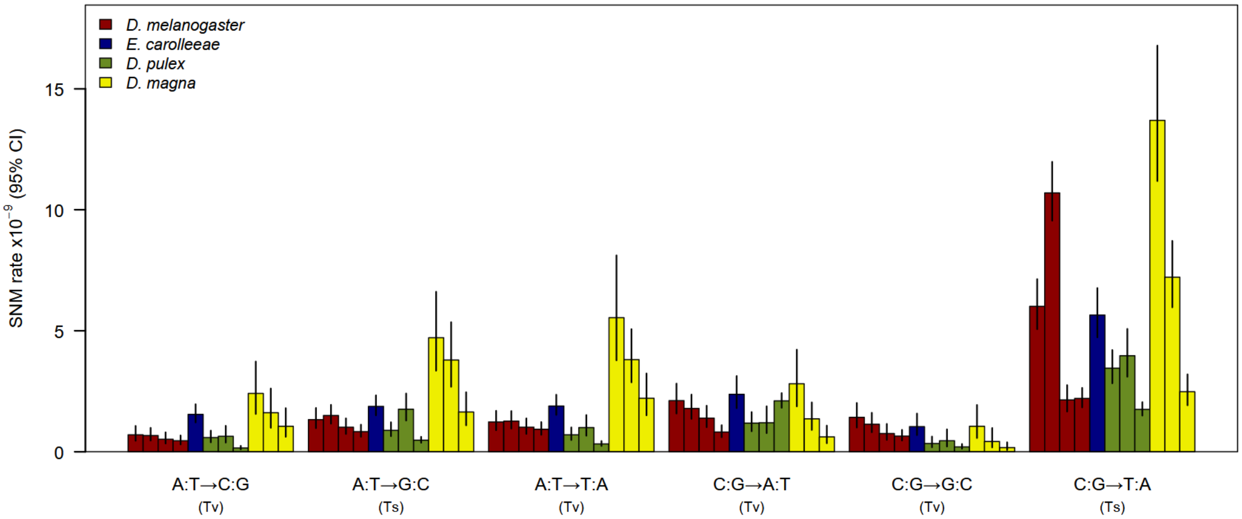


**Supplemental figure 4.** We visually compared the rate of each type of SNM across *Drosophila melanogaster*, *Daphnia pulex*, *Daphnia magna*, and *Eurytemora carolleeae*. Because some studies used a range of genetic backgrounds in their experiments, we plotted them separately here.
